# Coupled sidechain and backbone dynamics adjacent to active site tune substrate positioning in a *de novo* Kemp eliminase

**DOI:** 10.64898/2026.12.07.771984

**Authors:** Gessica M. Adornato, Sagar Bhattacharya, Lena Bergmann, Yuda Chen, James S. Fraser, Ivan V. Korendovych, Yang Yang, Peng Liu, William F. DeGrado

**Affiliations:** Department of Chemistry, University of Pittsburgh, Pittsburgh, PA 15260, USA; Department of Pharmaceutical Chemistry & Cardiovascular Research Institute, University of California, San Francisco, CA 94158, USA; Department of Bioengineering and Therapeutic Sciences, University of California, San Francisco, CA 94158, USA; Department of Chemistry & Biochemistry, Baylor University, Waco, TX 76798, USA; Department of Chemistry, University of California, Santa Barbara, CA 93106, USA; Department of Bioengineering, University of California, Santa Barbara, California 93106, USA; Biomolecular Science and Engineering (BMSE) Program, University of California Santa Barbara, Santa Barbara, California 93106, USA; Howard Hughes Medical Institute, University of California Santa Barbara, Santa Barbara, California 93106, USA; Institute of Multidisciplinary Research for Advanced Materials, Tohoku University, Aoba-ku, Sendai 980-8577, Japan

## Abstract

Enzymes designed from first principles provide a simple framework for understanding how sequence and dynamics combine to produce catalysis. Here, we study a Kemp eliminase KABLE2.5 (*k*_cat_/*K*_M_ = 3.2 × 10^6^ M^-1^s^-1^), which catalyzes a ring-opening elimination reaction using a carboxylate of Asp49 as a base. KABLE2.5 was engineered from a *de novo* protein, KABLE1, through two rounds of directed evolution, which introduced nine mutations throughout the protein sequence. The most important was a helix-destabilizing mutant Lys14Pro along with Ile12Phe in Helix 1, which helps frame the active site cavity. Earlier mechanistic studies suggested that these residues might introduce essential dynamics that enable the substrate to enter the active site. Here we use X-ray crystallography and MD simulations to test this hypothesis. Crystal structures of early intermediates during directed evolution that contain these key substitutions show that the I12F substitution substantially increases the range of conformations of the N- and C-terminal helices while positioning Phe12 to form a CH hydrogen bond with the general base, Asp49. In MD simulations, the sidechain and backbone conformations of Phe12 are thermodynamically coupled: the trans rotamer stabilizes an α-helical backbone relative to gauche^−^, and this combination is associated with the substrate residing at a catalytically active distance from Asp49. Finally, unlike previous Kemp eliminases, KABLE1.4 and KABLE2.5 show no Brønsted relationship between *k*_cat_/*K*_M_ and leaving group p*K*_a_, indicating that their activity is determined by molecular recognition rather than the intrinsic reactivity of the substrate.

## Introduction

Over the last century, scientists have been keenly interested in the mechanisms by which enzymes achieve remarkable rate enhancements and specificities (1, 2). Kinetic (3, 4) and spectroscopic investigations have brought a deep understanding of their mechanisms (5–9), and this understanding is being tested and refined through the design of enzymes from scratch. Early work along these lines focused on redesign of the active site of enzymes to introduce new activities (10–12). Modest activities were observed directly from initial computational designs (10–19), which were subsequently improved through rational substitutions and directed evolution (20–24). More recently, we and others have focused on *de novo* design of proteins, where both the sequence and the three-dimensional structure are designed from chemical principles rather than being taken from any natural protein (13, 16–19, 25). Initial activities are often encouraging, and the designs can in many cases be improved by directed evolution (26–28). The insights acquired during experimental optimization are not only valuable for future computational enzyme design but also deepen our understanding of enzyme catalysis.

Here we examine the chemical and dynamic basis for the activity of a *de novo* Kemp eliminase, KABLE2.5, which is the most catalytically active *de novo* enzyme lacking metal ions designed to date (18, 29), with maximum *k*_cat_ of 920 s^-1^ and *k*_cat_/*K*_M_ of 3.2 million M^-1^s^-1^ (25 °C) (18). These values are 100- and 30-fold greater than an “average” natural enzyme (30). The Kemp elimination reaction (31, 32) (Fig. 1A) has served as a benchmark for the design of protein catalysts, including catalytic antibodies and computationally redesigned natural enzymes (10, 14, 18, 20, 25–27, 31–33) over four decades. In this ring-opening reaction, a general base abstracts a proton from a C–H bond to form a cyanophenol. We recently designed a Kemp eliminase by considering several essential principles gleaned from physical organic chemistry and previous enzymological studies of mechanistically related natural enzymes (18). We chose a carboxylate to be the base for proton abstraction (34–38) and incorporated three features thought to contribute to enzymatic catalysis in general (39): 1) *Positioning of active site residues*: KABLE1 was designed to attack the substrate in a precise, pre-organized conformation to promote the reaction; 2) *Dehydration of the substrate and the catalytic base*: a deeply buried active site was designed to exclude bulk water, thereby increasing the basicity of the active site carboxylate, Asp49, and increasing the contributions of electric fields to catalysis (40–44); 3) *Substrate destabilization and relief of energetic frustration in the transition state*: Michaelis complexes are not optimized for binding affinity, but instead use part of the binding energy to create local electrostatic, geometric, and steric frustration, which is relieved as the substrate approaches the transition state (45). For the Kemp reaction, we took advantage of the change in partial charge on atoms as they approach the transition state, converting a relatively apolar aryl C–H into an increasingly polarized group as the reactant approaches the transition state.

**Fig. 1.**
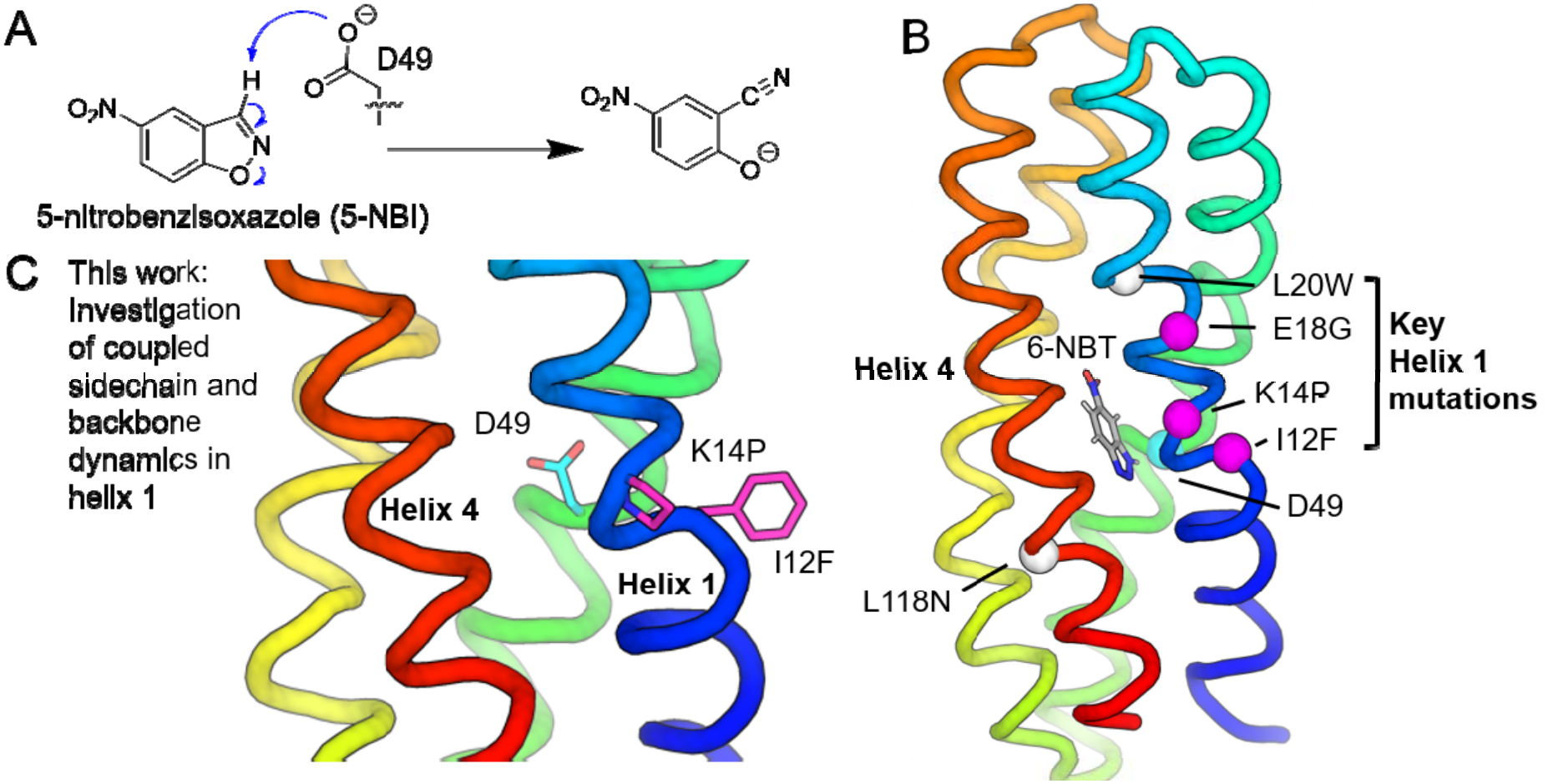
Role of helix 1 mutations in the evolution of the *de novo* KABLE Kemp eliminases. (**A**) The Kemp elimination reaction scheme; (**B**) KABLE2.5 structure with positions of key mutations in white, helix-disrupting mutations in pink and the catalytic base Asp49 in cyan; (**C**) Key sidechains relevant to helix 1 dynamics and catalytic base Asp49 shown on KABLE2.5. 6-NBT: 6-nitrobenzotriazole (transition state analogue).

The design of KABLE2.5 (Fig. 1B) began with a very simple four-helix bundle, which had originally served as a scaffold to bind porphyrins and small-molecule drugs (17, 48). The simplicity of its fold encouraged us to believe that an enzyme based on this scaffold might be more useful for illustrating physical principles of catalysis than larger and more complex natural enzymes, which bring additional structural and evolutionary complexities. Prior to our work, the most successful *de novo* Kemp eliminases were obtained only after extensive experimental optimization: HG3.17 was reached after evaluating many computational designs followed by 17 rounds of directed evolution (12, 20), while the highly active GNCA4 variant V4-4 required iterative computational design and screening of the resurrected ancestral scaffold (27, 33). We therefore were pleased that two out of ten of our initial computational designs had significant catalytic activity. One design, designated KABLE1 (18) (*k*_cat_/*K*_M_ = 460 M^-1^s^-1^, pH 8), provided the starting point for two-step evolution of a highly active enzyme.

We first performed saturation mutagenesis of residues within 5 Å of the active site (18). Four beneficial mutations (I12F, K14P, L20W, and L118N) were discovered to yield KABLE1.4, three of which were within a six-residue stretch near the middle of helix 1 (Fig. 1B). The largest effect of a single mutation was an 8.3-fold increase in activity afforded by mutating a lysine at position 14 in the center of helix 1 to a helix-breaking proline (Fig. 1C). Combining this mutation with L20W gave KABLE1.2, which increased activity 41-fold, and adding I12F gave KABLE1.3, which had a 148-fold increase relative to KABLE1. Finally, the addition of L118N gave KABLE1.4, which had *k*_cat_/*K*_M_ = 230,000 M^-1^s^-1^ (pH 8), which is within the range seen for natural enzymes and other highly evolved designed enzymes (Table 1) (30). The mutations L20W and L118N increased hydrogen bonding to the substrate, and molecular dynamics (MD) simulations suggested that Pro14 was important for dynamics (29), but the role of Phe12 remained unknown. Here we use X-ray crystallography to show how this residue works in combination with Pro14 to modulate the dynamics of the active site.

**Table 1.** Catalytic efficiency (*k*_cat_/*K*_M_) for key KABLE variants^*^ and other reported Kemp eliminases.

| **Protein** | **Key sequence changes** | ***k*<sub>cat</sub>, s<sup>-1</sup>** | ***K*<sub>M</sub>, mM** | ***k*<sub>cat</sub>/*K*<sub>M</sub>, M<sup>-1</sup>s<sup>-1</sup>** | **Relative activity compared to KABLE1** |
|---|---|---|---|---|---|
| KABLE1 |  | 0.09 ± 0.001 | 0.20 ± 0.01 | 460 ± 20 | 1 |
| KABLE1<sub>K14P</sub> | KABLE1 + K14P | 16 ± 4 | 4.3 ± 1 | 3,800 ± 1,400 | 8.3 |
| KABLE1.2 | KABLE1 + K14P + L20W | 12 ± 1 | 0.64 ± 0.10 | 19,000 ± 5,000 | 41 |
| KABLE1.3 | KABLE1 + K14P + L20W + I12F | 62 ± 3 | 0.90 ± 0.09 | 68,000 ± 8,000 | 148 |
| KABLE1.4 | KABLE1 + K14P + L20W + I12F + L118N | 99 ± 5 | 0.43 ± 0.05 | 230,000 ± 32,000 | 500 |
| KABLE2.5 | KABLE1.4 + E18G + L45I + F46L + K47R + R78G | 400 ± 30 | 0.16 ± 0.05 | 2,400,000 ± 800,000 | 5,200 |
| KABLE2.5<sub>G13A,P14A</sub> | KABLE2.5 + G13A + P14A | 12 ± 1 | 0.37 ± 0.06 | 32,400 ± 5,840 | 70 |
| *Previous Kemp Eliminases* |  |  |  |  |  |
| 34E4 (46, 47) |  | 0.66 | 0.12 | 5,500 | 12 |
| KE59 R13-3/11H (37) |  | 9.53 ± 0.62 | 0.16 ± 0.02 | 60,430 ± 2,000 | 131 |
| Des27.7-F113L (14) |  | 30.0 ± 8 | 0.25 ± 0.03 | 123,274 ± 40,707 | 267 |
| HG3.17 (20) |  | 700 ± 60 | 3.0 ± 0.3 | 230,000 | 500 |
| GNCA4 V4-4 (27) |  | 1,711 ± 267 | 3.9 ± 0.7 | 420,000 ± 10,000 | 913 |

\*KABLE kinetics were measured at pH 8.0 and 25 °C. Values quoted in the text from refs. (18, 29) are the maximum values reported for each variant; the values tabulated here were obtained under a single consistent set of conditions to allow direct comparison across variants.

An additional round of NMR-guided mutagenesis yielded KABLE2.5 (*k*_cat_/*K*_M_ = 2.4 × 10^6^ M^-1^s^-1^ and *k*_cat_ = 400 s^-1^, pH 8) (18, 29), whose activity is over an order of magnitude higher than any previous base-catalyzed Kemp eliminase (14, 20, 27, 28). One of the five beneficial mutations discovered by NMR-guided mutagenesis, E18G, added another helix-destabilizing substitution to helix 1 (Fig. 1B). A second mutation, R78G, introduced a helix-breaking Gly in helix 3, and the remaining mutations (L45I, F46L, and K47R) appeared to improve packing. Interestingly, the effects of single activating mutations were synergistic; i.e., beneficial mutations had larger effects when they were made in the presence of other activating mutations than in the original KABLE1 or KABLE1.4 background sequence (17, 18, 29, 49). This is different from many natural enzymes, where epistatic effects result in decreased activity when single mutants are combined (50–52). Thus, the KABLE proteins evolved on a smooth landscape in which mutations dispersed throughout the protein progressively improved activity.

To understand the basis for the rapid emergence of proficient activity in KABLE2.5, we conducted NMR, hydrogen-deuterium exchange (HDX), classical MD simulations, and hybrid quantum mechanics/molecular mechanics simulations (29). We found that the binding of a transition state analogue (TSA), 6-nitrobenzotriazole, stabilized the protein towards HDX at residues distant from the active site of KABLE2.5. By contrast, binding of TSA was largely uncoupled from changes in HDX in the original KABLE1. We also observed that binding of TSA increased rigidity and thermodynamic coupling between the TSA binding and local stability throughout the structure of KABLE2.5 from NMR and MD simulations. Thus, the entire KABLE2.5 protein contributed to catalysis. However, not every position became more ordered in KABLE2.5 versus KABLE1. Indeed, just the opposite effect was seen near the center of helix 1 near Pro14 where we found that activating substitutions led to an increase in flexibility and dynamics.

This paper addresses two features that were not evaluated previously. While we observed qualitative differences in the dynamics of the protein by MD simulations, our conclusions were limited to observations based on per-residue RMSF (29) without evaluating the detailed nature of the conformational transitions, and how they connect to catalysis. In particular, to evaluate the role of conformational flexibility, here we evaluated the effect of changing Gly13 and Pro14 to Ala, the most helix-promoting residue of the commonly occurring amino acids (53). The value of *k*_cat_/*K*_M_ for the resulting G13A,P14A double mutant was 74-fold lower than that of the parent KABLE2.5, but still 70-fold more active than KABLE1 (Table 1). Here we performed MD simulations of KABLE2.5_G13A,P14A_ to evaluate the effects of mutations at the crux of this dynamic region.

Finally, a hallmark of enzymes is their extreme substrate specificity, which is generated by their highly complementary geometric and physicochemical fit with their substrates (3, 4). Enzymes discriminate between substrates based on molecular recognition of their chemical and physical interactions, rather than the intrinsic activity of the substrate towards the corresponding chemical reaction. However, prior to KABLE2.5, Kemp eliminases showed just the opposite behavior. Previous work found that the values of *k*_cat_/*K*_M_ of all Kemp eliminases investigated (54, 55) instead correlated with the intrinsic base-lability of the substrates, and there was an inverse correlation between the p*K*_a_ of the leaving group and the corresponding value of log(*k*_cat_/*K*_M_), according to a Brønsted relationship. Houk and Hilvert first noticed this effect when evaluating catalytic antibodies (54), and they proposed that Kemp eliminases that show a linear Brønsted relationship catalyze the reaction by “non-specific medium effects” rather than more specific enzyme-like molecular recognition. Herschlag and coworkers came to a similar conclusion from examination of a large range of Kemp eliminases (55). Even the most active Kemp eliminases developed before this work showed this phenomenon of non-specific medium effects (20, 54). Here, we show that KABLE2.5’s high activity is quite specific to the shape of the substrate, and that there is no correlation with the intrinsic reactivity of the substrate. Thus, KABLE2.5 shows the hallmarks of enzymatic molecular recognition.

## Results and Discussion

### Crystallographic analysis of KABLE1.2 and KABLE1.3 shows that Pro14 and Phe12 modulate structure and dynamics

We determined crystallographic structures of KABLE1.2 (PDB code: 9N0I), which contains the K14P and L20W mutations, as well as KABLE1.3 (PDB code: 9N0K), which additionally contains I12F. Serendipitously, both proteins crystallized in the same space group, with six monomers in the asymmetric unit, which provides a measure of the structure and malleability of the two proteins. They also were solved to the same resolution (2.1 Å). The δ C–H of proline is particularly acidic compared with other C–H bonds in amino acids (57–59) and hence is able to make weak C–H…O=C hydrogen bonds (Fig. 2A) (60, 61). Because the interactions are weak, the interacting groups are not held as rigidly as in a conventional H-bond, typically leading to local variability. Surprisingly, the N-terminus of KABLE1.2 is relatively ordered, with most sites having a B-factor of less than 5 Å^2^ until the addition of Phe at position 12 in KABLE1.3 (Fig. 2B). Thus, the introduction of Pro14 alone leads to local alteration of the structure, but not an increase in structural variability.

**Fig. 2.**
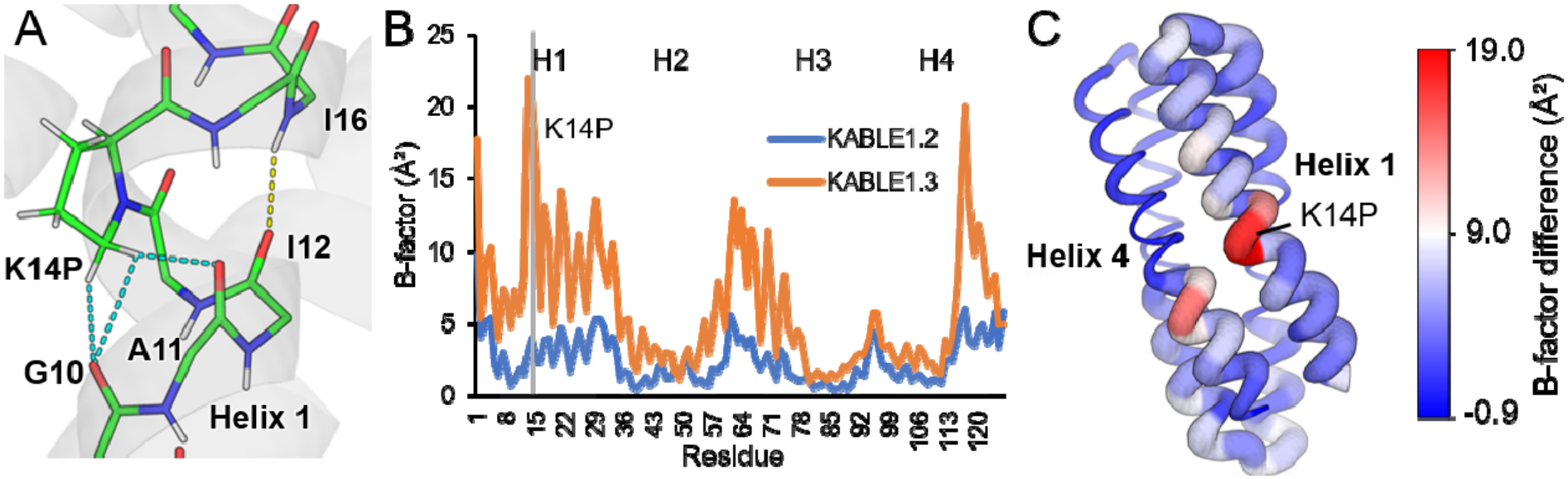
Crystallographic analysis of KABLE1.2 and KABLE1.3. (**A**) Crystal structure of KABLE1.2 showing Pro14 hydrogen bonding as cyan dotted lines and inter-backbone hydrogen bonding between Ile12 and Ile16 consistent with a 3_10_ turn as a yellow dashed line; (**B**) B-factors for the backbone heavy atoms of KABLE1.2 and KABLE1.3 with grey boxes labeled H1, H2 etc. for each helix and a grey vertical line showing the position of the K14P mutation; and (**C**) Diagram representing the B-factor difference between KABLE1.2 and KABLE1.3, where helix thickness is proportional to the B-factor of each residue and color denotes the B-factor difference, with red indicating residues with a higher B-factor in KABLE1.3.

The substitution of Phe for Ile in KABLE1.3 at position 12 substantially increases the structural variability of the protein as compared to KABLE1.2 (Fig. 2C). The mean B-factor of the backbone atoms in the N-terminus from residues 1 to 20 changes from 3.2 Å^2^ in KABLE1.2 to 9.7 Å^2^ in KABLE1.3. The structurally adjacent C-terminal helix 4, which also helps frame the active site, shows a similar effect, going from 4.3 Å^2^ to 9.1 Å^2^. The increase in flexibility is likely a consequence of Phe12 not packing as efficiently at the interface with helix 2.

A potentially important consequence of the introduction of Phe12 is that its benzylic proton is positioned to make a CH hydrogen bond (<3.5 Å heavy atom to heavy atom) with the carboxylate of Asp49 in half of the superposed structures (61) (Supplementary fig. S1). This interaction, which is lacking in KABLE1.2, appears to help orient Asp49 appropriately for catalysis.

### MD simulations show that helix 1 in KABLE undergoes dynamic transitions gated by the rotamer of Phe12

Our previous MD simulations of KABLE1, KABLE1.4, and KABLE2.5 (29) were conducted in the substrate-free form or in the presence of either substrate (5-nitrobenzisoxazole) or a TSA (6-nitrobenzotriazole). This work identified the region surrounding Pro14, which houses the most activating mutations, as highly dynamic in evolved variants. The dynamics were hypothesized to arise from changes in the helix potential of Pro14 and sequentially neighboring residues. To help separate the effects of local helix-forming potential from more distributed effects of substitutions that are distant in sequence, we have now computed 1-microsecond simulations of the helix-stabilizing double mutant KABLE2.5_G13A,P14A_ in the substrate-bound state (Fig. 3). Previously, we showed that KABLE1 has minimal conformational fluctuation in this region of the protein, when compared to KABLE1.4 and KABLE2.5 (29). Interestingly, the double alanine mutant KABLE2.5_G13A,P14A_ shows flexibility between KABLE1 and KABLE1.4, indicating that mutations beyond G13A and P14A must contribute to an increase in dynamics in this region (Fig. 3A). This finding is in concert with the earlier conclusion that the full protein contributes to the dynamics and activity of KABLE2.5, rather than being a phenomenon localized within specific regions of the protein. It also is consonant with the fact that the value of *k*_cat_/K_M_ for the G13A,P14A double mutant of KABLE2.5 was 74-fold lower than that of the parent protein, but still 70-fold more active than KABLE1 (Table 1). Considering the earlier crystallographic evidence of Phe12 having a helix-destabilizing effect, we decided to focus particular attention on this residue.

**Fig. 3.**
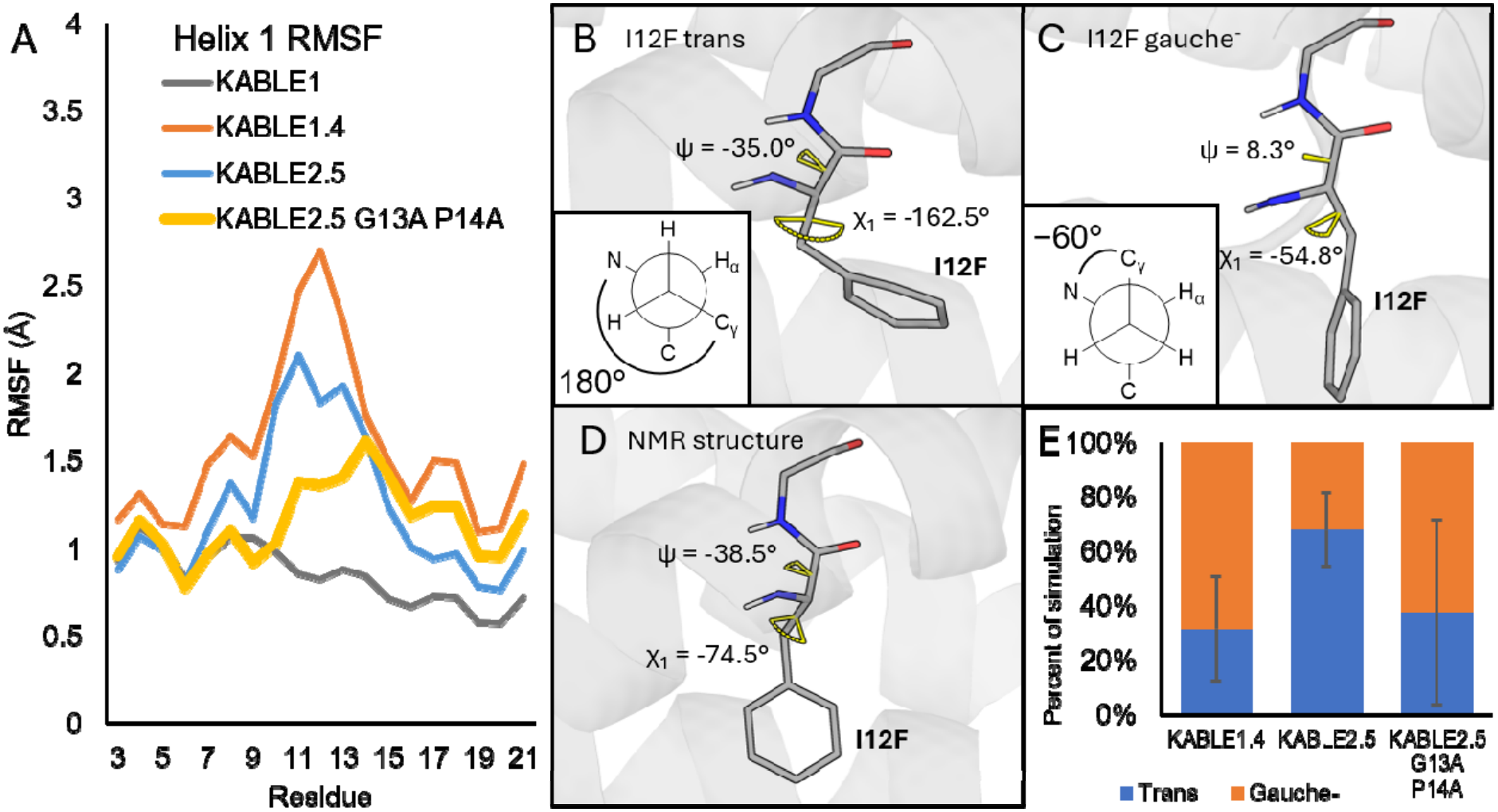
Flexibility and conformations of helix 1. (**A**) Backbone heavy atom RMSF of the protein–substrate complex; sample frames showing Phe12 in the (**B**) trans and (**C**) gauche^−^ rotamer; (**D**) structure from the NMR ensemble of KABLE2.5 highlighting key angles of Phe12; (**E**) population of different Phe12 χ_1_ states during MD with error bars representing standard deviation across three replicas.

The phenylalanine sidechain at Phe12 adopts two conformers during MD simulations of KABLE1.4, KABLE2.5, and KABLE2.5_G13A,P14A_, trans and gauche^−^ (62) (Fig. 3B, C). Interestingly, we also observed considerable variability in Phe12’s backbone ψ angle (63), which frequently adopted torsional angles that deviate substantially from the ideal α-helical torsion (−47°) (56). While there is some coupling between the observed frequencies of the sidechain χ_1_ and the ψ angles, all combinations are observed. Fig. 3B–D shows examples of Phe12 with χ_1_ and the ψ backbone angle in distinct geometries: Fig. 3B shows χ_1_ trans and ψ in an α-helical conformation; Fig. 3C illustrates χ_1_ gauche^−^ and ψ non-α-helical; and Fig. 3D shows a frame of the ensemble of NMR structures computed for KABLE2.5 with χ_1_ gauche^−^ and helical ψ. Fig. 3E shows that the trans conformer of Phe12 is approximately two-fold more frequently observed in MD simulations of KABLE2.5 than in the less active KABLE1.4 and KABLE2.5_G13A,P14A_ variants. (KABLE1 is excluded because residue 12 is an isoleucine in this variant.) The variance in the sidechain angles was also smaller in KABLE2.5 than in KABLE1.4 and KABLE2.5_G13A,P14A_. None of the variants included a significant population of gauche^+^.

### Interdependence of sidechain and backbone conformation of Phe12

Next, we examined the coupling between the backbone ψ angles at residue 12 and sidechain conformation. Full Ramachandran plots show that ψ alone captures the backbone variance at this position, with φ remaining between −120° and −60° over the course of simulation (Supplementary Fig. S2), so we examined the distribution of ψ while Phe12 occupied different χ_1_ conformations. KABLE1 (Fig. 4A) shows a single monodisperse peak near ψ = −50°, which was expected given that this variant was fully α-helical in this region in our simulations. For variants with Phe12 (KABLE1.4, KABLE2.5, and KABLE2.5_G13A,P14A_) (Fig. 4B–D), the trans rotamer had the most population density in the α-helical ψ region. KABLE2.5’s trans population was 97% near α-helical, with KABLE1.4 at 83% with a small peak near 140° (17%). The α-helical-consistent ψ population for the double mutant fell significantly to just 31%, with the remaining population close to that seen in 3_10_ helices (56).

**Fig. 4.**
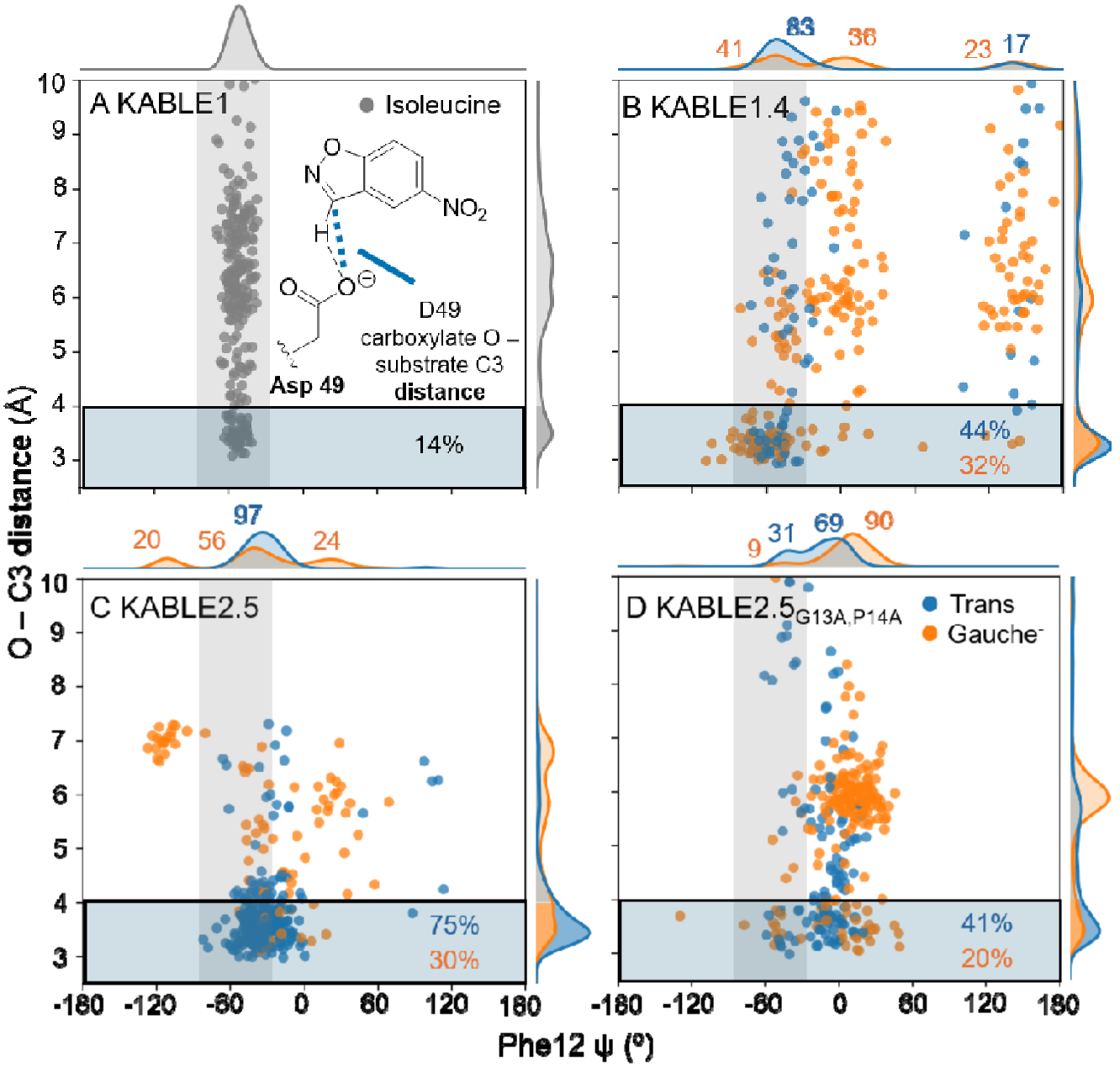
Substrate distance and Phe12 ψ angle for each state. Scatter plots show the catalytic distance, defined as the distance between the carboxylate base oxygen and scissile substrate C-H bond, and the Phe12 ψ angle during MD for (**A**) KABLE1, (**B**) KABLE1.4, (**C**) KABLE2.5, and (**D**) KABLE2.5_G13A,P14A_. The most active distance is defined as less than 4 Å, shown as a shaded blue box (64–66). The α-helical ψ region is shaded in gray.

Turning to the gauche^−^ rotamer of Phe12, we find that this sidechain conformation is associated with considerably greater backbone conformational variability, with three distinct ψ angles for KABLE1.4 and KABLE2.5. In this population, only 41% (KABLE1.4) and 56% (KABLE2.5) of the ψ angles are associated with an ideal α-helix. Both KABLE1.4 and KABLE2.5 had an additional peak at ψ = 10° (36% and 24% in the two proteins, respectively), and each of these proteins had additional peaks at 140° (23%) and −130° (20%), respectively. Thus, a gauche^−^ conformation is far more permissive of diverse ψ angles in KABLE1.4 and KABLE2.5, which have Pro14, than in KABLE1 and the double mutant, which have similar ψ angle distributions close to that seen for an α-helix and 3_10_ helix.

To quantify this coupling, we calculated an apparent equilibrium constant for forming an α-helical backbone, *K* = [α-helical ψ]/[non-α-helical ψ], separately for the trans and gauche^−^ populations of each protein and converted these values to free energies (Δ*G* = −*RT* ln *K, T* = 300 K) (Table 2). With Phe12 in the trans rotamer, the α-helical backbone was favored in KABLE1.4 (Δ*G* = −0.95 kcal/mol) and strongly favored in KABLE2.5 (Δ*G* = −2.07 kcal/mol). In the double mutant it was disfavored (Δ*G* = 0.48 kcal/mol), consistent with this variant’s shift toward 3_10_-like ψ angles. In every protein, the gauche^−^ rotamer destabilized the α-helical backbone relative to trans, by 1.16, 1.93, and 0.90 kcal/mol for KABLE1.4, KABLE2.5, and KABLE2.5_G13A,P14A_, respectively. The effect was largest in KABLE2.5, where the gauche^−^ rotamer converted a strongly helical backbone into a nearly isoenergetic mixture of helical and non-helical states (Δ*G* = −0.14 kcal/mol). Thus, the sidechain and backbone conformations at position 12 are thermodynamically coupled. The gauche^−^ rotamer stabilizes non-helical conformations of the backbone, and by the same thermodynamic cycle, an α-helical backbone favors the trans rotamer by an equal ΔΔ*G*.

**Table 2.** Relative stability of α-helical backbone conformation in each conformational state.

| **Protein** | **Conformation** | **α-helical %** | **Non-α-helical %** | ***K*** | **Δ*G* (kcal/mol)** | **ΔΔ*G* (kcal/mol)** |
|---|---|---|---|---|---|---|
| KABLE1.4 | trans | 83 | 17 | 4.88 | −0.95 | 1.16 |
|  | gauche<sup>−</sup> | 41 | 59 | 0.69 | 0.22 |  |
| KABLE2.5 | trans | 97 | 3 | 32.3 | −2.07 | 1.93 |
|  | gauche<sup>−</sup> | 56 | 44 | 1.27 | −0.14 |  |
| KABLE2.5<sub>G13A,P14A</sub> | trans | 31 | 69 | 0.45 | 0.48 | 0.90 |
|  | gauche<sup>−</sup> | 9 | 91 | 0.10 | 1.38 |  |

### Backbone α-helicity and trans conformation at Phe12 combine synergistically to stabilize the substrate at a catalytically active distance

Analysis of the distance between the substrate carbon and abstracting carboxylate oxygen shows that the trans conformational state of the Phe12 sidechain and a backbone ψ angle consistent with α-helicity are both associated with a closer catalytic distance compared to the gauche^−^ state and distorted backbone ψ angle. Fig. 4 shows the distance between the carboxylate base oxygen and scissile substrate C-H bond, where the most catalytically active geometry is defined by a O…C distance under 4 Å (64–66). While the substrate spends only 14% of the simulation at a catalytically active distance in KABLE1 (Fig. 4A), this population is significantly increased in KABLE1.4 (Fig. 4B), particularly when Phe12 is in the trans conformation (44%). This population increases further in KABLE2.5 (Fig. 4C) to 75% of the trans conformation frames. When Phe12 is in the gauche^−^ conformation in KABLE1.4 and KABLE2.5, not only does the population move away from an α-helical-consistent ψ, but the substrate also resides at a catalytically active distance far less often (32% of frames in KABLE1.4 and 30% in KABLE2.5). The double mutant variant (Fig. 4D), on the other hand, shows a much lower propensity towards a helical ψ angle and trans χ_1_ at Phe12, and correspondingly, shows a much lower percentage of catalytically active frames. The RMSF of the substrate matches this trend, with the lowest RMSF in KABLE2.5 (1.4 Å) and KABLE2.5_G13A,P14A_ having an RMSF close to KABLE1.4 (2.4 Å and 2.5 Å, respectively). This shows that the sidechain conformation and the backbone angle at Phe12 both contribute to stabilizing the substrate at a catalytically active distance.

### KABLE variant catalytic activity is not dependent on the intrinsic reactivity of the substrate

Investigations of previous Kemp eliminases showed that the value of *k*_cat_/*K*_M_ for analogs of nitrobenzisoxazole scaled with the electron-withdrawing character of the leaving group (and hence the overall chemical reactivity of the substrate), rather than the shape and other molecular characteristics of the substrate (32, 54, 55). To determine whether this trend also applies to KABLE1.4 and KABLE2.5, we evaluated whether the rate of enzyme-catalyzed elimination followed a linear Brønsted relationship over a wide range of electron-withdrawing and electron-releasing groups (31, 32). In contrast to earlier Kemp eliminases, we found no correlation between *k*_cat_/*K*_M_ or *k*_cat_ and the p*K*_a_ of the corresponding leaving groups for a set of seven substrates (Fig. 5, Table 3, Supplementary table S1). This indicates that both KABLE1.4 and KABLE2.5 are specialists, because *k*_cat_/*K*_M_ is determined by molecular recognition and not only the intrinsic reactivity of the substrate.

**Table 3.** Brønsted relationships for previously reported Kemp eliminases and reference reactions, compared with KABLE1.4 and KABLE2.5.

| **Protein** | ***β*<sub>LG</sub>** | **pH** |
|---|---|---|
| Acetate in water (67) | −0.60 | 5.86 |
| Acetate in acetonitrile (67) | −0.85 | 5.86 |
| KE59 R2-4/3D (37) | −1.76 | 7.25 |
| KE59 R4-5/11B (37) | −1.35 | 7.25 |
| KE59 R9-1/4A (37) | −1.23 | 7.25 |
| KE59 R13-3/11H (37) | −1.26 | 7.25 |
| HG3.17 (20) | −1.36 | 7.4 |
| tKSI D38N (55) | −0.96 | 9.5 |
| KABLE1.4/KABLE2.5 | N/A | 8.0 |

**Fig. 5.**
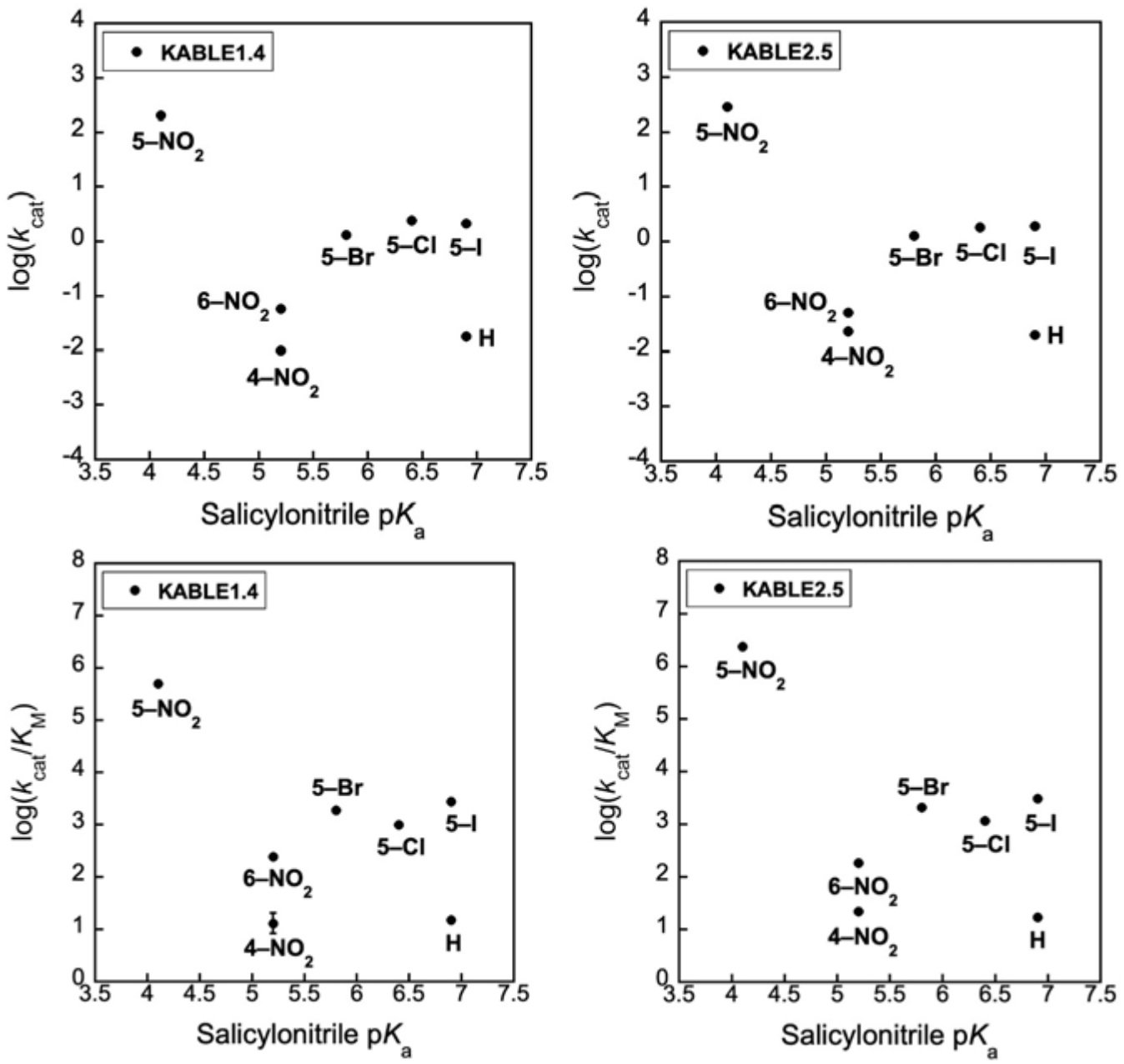
Brønsted plots for ring-opening of substituted benzisoxazoles show that there is no relationship between the reactivity of the substrate and the leaving group p*K*_a_ for the KABLE1.4- and KABLE2.5-catalyzed reactions. Error bars represent standard deviation of three independent measurements. Table 3 compares the Brønsted relationships from previous studies with the current work.

## Conclusions

Together, these results identify the conformational behavior of helix 1, centered on Phe12, as a key contributor to the high activity of KABLE2.5. Crystal structures of KABLE1.2 and KABLE1.3 show that Pro14 introduces a local 3_10_ distortion and that the I12F substitution substantially increases the structural variability of the N- and C-terminal helices, while positioning Phe12 to form a CH hydrogen bond with the catalytic base Asp49. MD simulations reveal that the Phe12 sidechain rotamer and the local backbone ψ angle are thermodynamically coupled, with the gauche^−^ rotamer destabilizing the α-helical backbone by 0.9–1.9 kcal/mol relative to trans. KABLE2.5 most strongly populates the trans, α-helical state, and this combination is associated with the substrate residing at a catalytically active distance from Asp49. The intermediate flexibility of KABLE2.5_G13A,P14A_ indicates that mutations beyond Gly13 and Pro14 also contribute to these dynamics. Finally, the absence of a Brønsted relationship for KABLE1.4 and KABLE2.5 suggests that, unlike earlier Kemp eliminases, their activity is governed by molecular recognition rather than only the intrinsic reactivity of the substrate. These findings indicate that tuning the conformational equilibria of secondary structure adjacent to the active site may offer a useful lever for *de novo* enzyme design.

## Acknowledgments

W.F.D. thanks Michael Klein for over three decades of collaboration and leadership in the area of molecular design and molecular dynamics and multi-scale modeling. MD simulations were carried out at the University of Pittsburgh Center for Research Computing and Data, supported by NSF award number OAC-2117681, and the Advanced Cyberinfrastructure Coordination Ecosystem: Services & Support (ACCESS) through allocation CHE140139, which is supported by NSF grants OAC-2138259, OAC-2138286, OAC-2138307, OAC-2137603, and OAC-2138296. Galen Correy is acknowledged for his contribution to crystallizing the KABLE variants.

## Funding

W.F.D. discloses support for the research of this work from the National Science Foundation (CHE-2528384 and MCB-2306190), and the National Institutes of Health (R35GM122603). I.V.K. is thankful for funding support from the National Institutes of Health (NIH R35GM119634) and Welch Foundation (AA-2198-20240404). P.L. acknowledges support from the National Science Foundation (ITE-2448848). G.M.A. is a National Science Foundation Graduate Research Fellow (DGE-2139321). Y.Y. is grateful to the Department of Energy (DE-SC0025389) for financial support. Y.Y. is an Alfred P. Sloan Research Fellow (FG-2024-22244), a Camille Dreyfus Teacher-Scholar Awardee (TC-25-084), a David & Lucile Packard Fellow (2023-76169) and a Howard Hughes Medical Institute Freeman Hrabowski Scholar. S.B. is the Connie and Bob Lurie Fellow of the Damon Runyon Cancer Research Foundation (DRG-2522-24). S.B. is the recipient of a postdoctoral independent research grant (7032759) from the Program for Breakthrough Biomedical Research, which the Sandler Foundation partially funds. J.S.F. and L.B. acknowledge support from the National Institutes of Health (NIH GM145238). The funders have no role in study design, data collection and analyses, and decision to publish or preparation of the manuscript.

## Author contributions

Gessica M. Adornato conducted simulations, analyzed data and contributed to writing the paper; Sagar Bhattacharya conducted enzyme kinetics, analyzed data and contributed to writing the paper, Ivan V. Korendovych contributed to writing the paper, Yang Yang contributed to writing the paper, James Fraser and Lena Bergmann contributed to analysis of crystal structures and writing the paper, Peng Liu analyzed data and contributed to writing the paper, William F. DeGrado analyzed data and contributed to writing the paper.

## Competing interests

Authors declare no competing interests.

## Data, code, and materials availability

All data are available in the main text or in the Supplementary Information. Crystallographic structures of KABLE1.2 and KABLE1.3 are deposited in the Worldwide Protein Data Bank: wwPDB (https://www.wwpdb.org) under the PDB accession codes 9N0I and 9N0K, respectively.

## Notes

### Competing Interest Statement

The authors have declared no competing interest.

