## Supplementary Information for "Coupled sidechain and backbone dynamics adjacent to active site tune substrate positioning in a *de novo* Kemp eliminase"

**Affiliations:**

*Corresponding author. Email: [pengliu@pitt.edu](mailto:pengliu@pitt.edu), [bill.degrado@ucsf.edu](mailto:bill.degrado@ucsf.edu)

**This file includes:**

Supplementary figures S1-S4

Supplementary tables S1-S3

**Materials and Methods**

Chemicals and reagents

Buffer salts were purchased from Biobasic, Inc. and Santa Cruz Biotechnology, Inc. Buffers were made using MilliQ water (Advantage A10 System, EMD Millipore). 1,2-Benzisoxazole was received from Sigma-Aldrich. All the other substituted benzisoxazoles were obtained from A2B Chem.

**Protein expression and purification**

Proteins were expressed and purified following the protocol as described before(1)(2). The plasmids encoding KABLE1.4 and KABLE2.5 variants, cloned into pET29b(+) vector with NdeI and XhoI restriction sites were obtained from Twist Biosciences, transformed into *E. coli* BL21(DE3) (C2527H, New England Biolabs), and plated on LB agar plate with 50 µg mL^-1^ kanamycin (Thermo Scientific). This same kanamycin concentration was used throughout the experiment. Single colonies were inoculated into 15 mL LB medium containing kanamycin and grown at 37 °C, 220 rpm for 5-6 hours. 10 mL of starter culture was then diluted into 1 L of LB with kanamycin and allowed to grow at 37 °C until *A*_600_ reached 0.6-0.8. Culture was induced upon the addition of 0.5 mM isopropyl-β-D-1-thiogalactopyranoside (IPTG) (Apex Bioresearch Products) and grown at 30 °C for 20 hours. Cells were harvested by centrifugation (Sorvall Legend RT+, Thermo Scientific) at 4 °C, 4,150 rpm for 15 min, flash frozen in liquid nitrogen, and stored at −80 °C.

For protein purification, cells were resuspended in buffer A (25 mM Tris, pH 8.0, 20 mM imidazole, 300 mM NaCl). Cell lysis was done upon sonication (Sonic Dismembrator Model 500, Fisher Scientific) for 10 min (20 s pulse, 20 s rest) at an amplitude 30%. To isolate the soluble fraction, centrifugation was performed at 4 °C, 20,000g for 30 min. The lysate was loaded onto a Ni-NTA gravity column (Hispur, Thermo Scientific) pre-equilibrated with buffer A, washed, and eluted using buffer B (25 mM Tris, pH 8.0, 250 mM imidazole, 300 mM NaCl). Protein fractions identified by Bradford assay were combined, concentrated to 3 mL using 10K MWCO spin concentrator (Amicon Ultra, Millipore Sigma), and exchanged into TEV cleavage buffer (50 mM Tris, pH 8.0, 75 mM NaCl) using desalting column (BioRad, 10 DG). TEV protease (at protein-to-protease absorbance (*A*_280_) ratio of 100:1) along with EDTA (0.5 mM, pH 8.0, Promega) and DTT (1 mM, Research Products International) was added to cleave the N-terminal His_6_-tag. Protein was incubated at 37 °C for 12-14 hours, exchanged into buffer C (20 mM HEPES, pH 7.0, 100 mM NaCl). Protein fractions were then passed through Ni-NTA column to remove the protease. Final purification was performed on GE Healthcare AKTA FPLC system with Superdex 75 Increase 10/300 column in buffer C. Protein concentrations were determined by measuring the absorbance at 280 nm using extinction coefficient determined by Expasy ProtParam tool (<https://web.expasy.org/protparam/>).

**Kinetic characterization**

The initial rates for Kemp elimination for all the kinetic assays were corrected for the background rates in the appropriate buffers without the enzyme. Product for 5-nitrobenzisoxazole (2-hydroxybenzonitrile) concentration was determined using extinction coefficient of 15,800 M^-1^cm^-1^ at 380 nm. For 1,2-benzisoxazole and the other substituted benzisoxazoles, extinction coefficient of the respective product at the maximum wavelength (Supplementary table S1) was used to determine the product concentration. Catalytic efficiency (*k*_cat_/*K*_M_) as well as individual kinetic parameters (*k*_cat_ and *K*_M_, where applicable) were determined by fitting the dependence of initial rates on substrate concentration ranging from 100 µM to 1 mM to the Michaelis-Menten equation *v*_0_ = *k*_cat_[E][S]/(*K*_M_+[S]), where *v*_0_ is the initial velocity, [E] and [S] are enzyme and substrate concentrations, respectively (Supplementary fig. S3-S4, Supplementary table S2-S3). All the substrates were prepared in acetonitrile as 100 mM stock, which was further diluted in buffer to prepare working solutions of various substrate concentrations. The reactions were initiated by mixing enzyme in buffer and solutions of 5-NBI in 1:3 ratio in 96-well plate (Genesee Scientific). The final reaction mixtures contained enzyme (1-1000 nM) in buffer, 1.5% acetonitrile (to maintain the constant final concentrations of the substrate), and variable concentrations of substrate. Product formation was monitored on a plate reader (BioTek Synergy neo2, Serial: 22052011) at 25 °C for 10 min with the minimum kinetic interval determined by manufacturer provided software (Gen 5, version 3.12). Slopes of the linear portion for each individual run from all three measurements were averaged, and after subtracting the mean slope of the control solution set from that of the catalyst solution set, initial rates (*v*_0_) were determined. The initial rates, under a series of substrate concentrations in a specified buffer, were used to fit the *k*_cat_ and *K*_M_ using the Michaelis-Menten equation in KaleidaGraph (Synergy Software, v 5.0.6).

**Molecular dynamics (MD) simulations**

Classical MD simulations were performed for KABLE2.5 G13A P14A for the protein-5-nitrobenzisoxazole (substrate) complex. Starting structures were derived from the AlphaFold3 server(3). The substrate was inserted by alignment to 6-nitrobenzotriazole-complexed KABLE2.5 NMR structure. The protonation states of all residues were determined using the H++ server(4)(5)(6)(7). The protein and ligands were parameterized using Gaussian 16(8) and the Antechamber program of Amber 24(9)(10). Ligand partial charges were generated by RESP charge fitting(11) on geometry-optimized structures using the Merz-Singh-Kollman scheme(12)(13) on electrostatic potentials generated at the B3LYP/6-31g(d) level of theory(14)(15)(16)(17). All other small molecule parameters were generated by Antechamber using the second-generation general Amber force field (gaff2)(18). The Amber ff19SB force field was used to treat the protein(19). The simulation box was built by placing the protein in a pre-equilibrated cuboid water box with periodic boundary conditions using the OPC water model(20) and 8 Å of padding from the protein. Sodium and chloride ions were added to reach a charge-neutral 100 mM NaCl concentration to match experimental conditions using the SLTCAP server(21). Simulations were carried out using the pmemd module(22,23) of the GPU-accelerated Amber 24 software(10). Simulations began with 2000 steepest-descent minimization steps followed by a maximum of 8000 conjugate gradient minimization steps. The system was then gently heated to 293 K over 50 ps in the NVT ensemble with a Langevin thermostat and a timestep of 1 fs. During minimization and heating, protein backbone heavy atoms were restrained with harmonic potentials of 10 kcal/mol• Å^2^. The system was then equilibrated in the NPT ensemble with a pressure of 1 atm maintained by the Berendsen barostat and a timestep of 2 fs. The restraints on the protein backbone heavy atoms were ramped down from 10 kcal/mol• Å^2^ to 0 kcal/mol• Å^2^ over 11 equilibration steps of 100 ps each, totaling 1.1 ns. Finally, unrestrained production simulations were run under the same conditions as equilibration. Three independent replicas were run. The SHAKE algorithm was used to treat hydrogen atoms(24), Lennard-Jones and electrostatic interactions cut-offs were set to 8 Å, and long-range electrostatics were calculated using the particle-mesh Ewald method(25). Subsequent analysis was carried out using the CPPTRAJ module(26).

**Supplementary Figures**

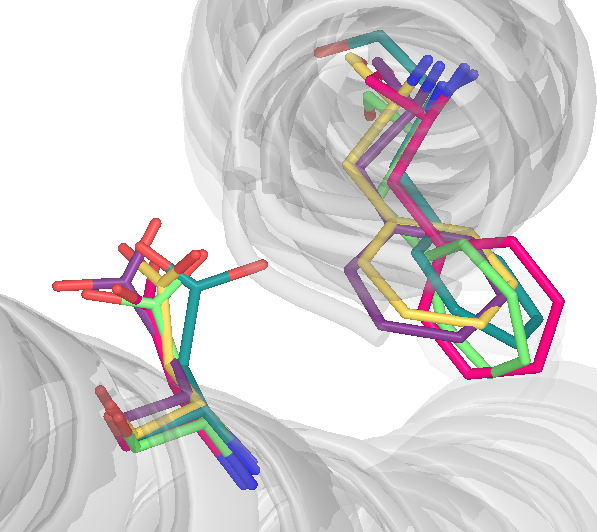

D49

I12F

**Supplementary figure S1. KABLE1.3 crystallographic structure ensemble showing the interaction between the benzylic proton of I12F and D49.**

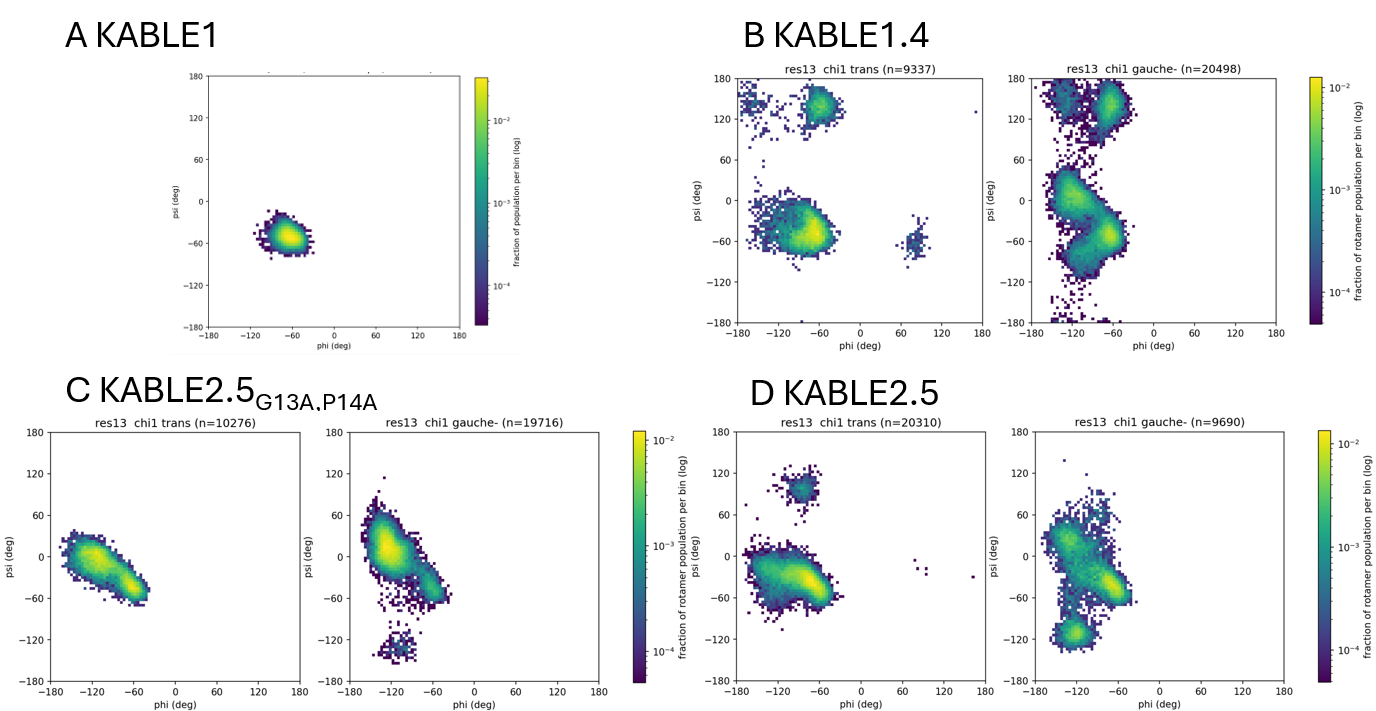

**Supplementary figure S2. Full Ramachandran plots for I12(F).**

| 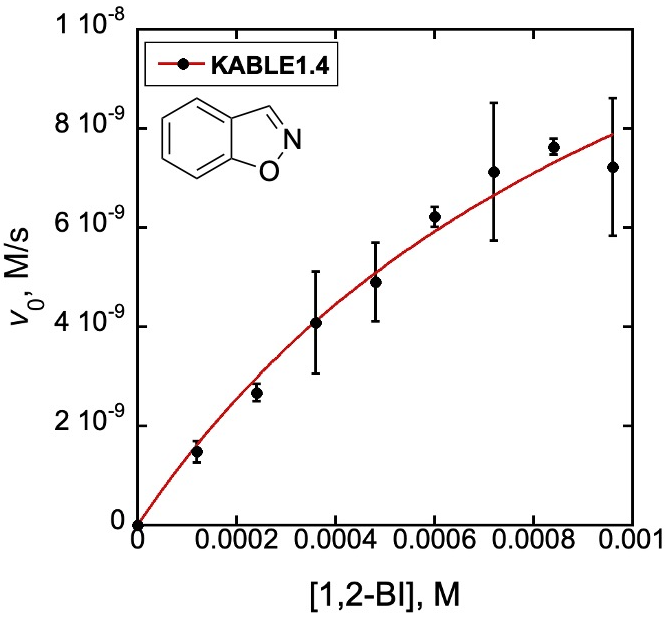 | 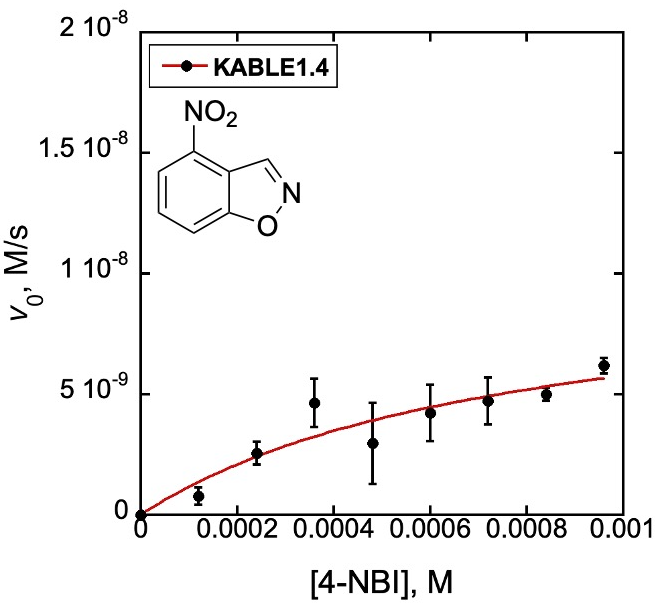 | 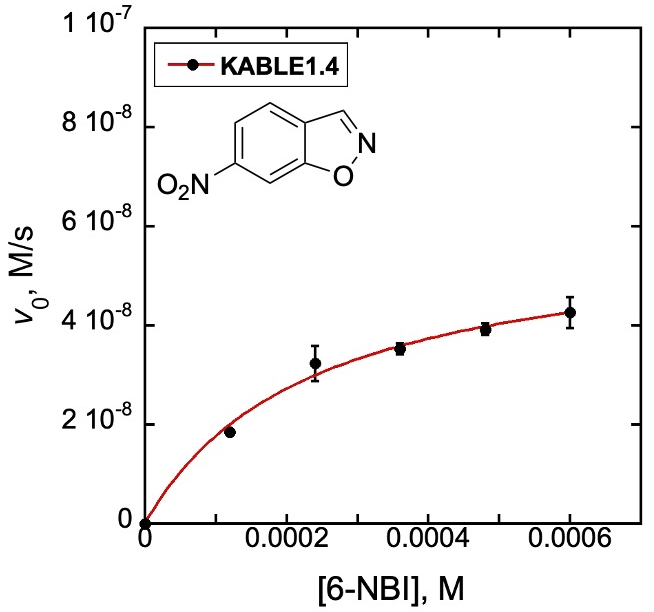 |
| --- | --- | --- |
| 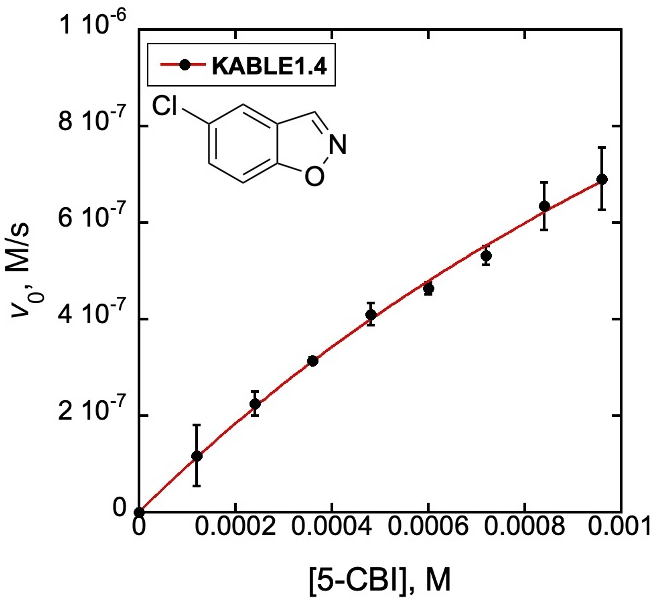 | 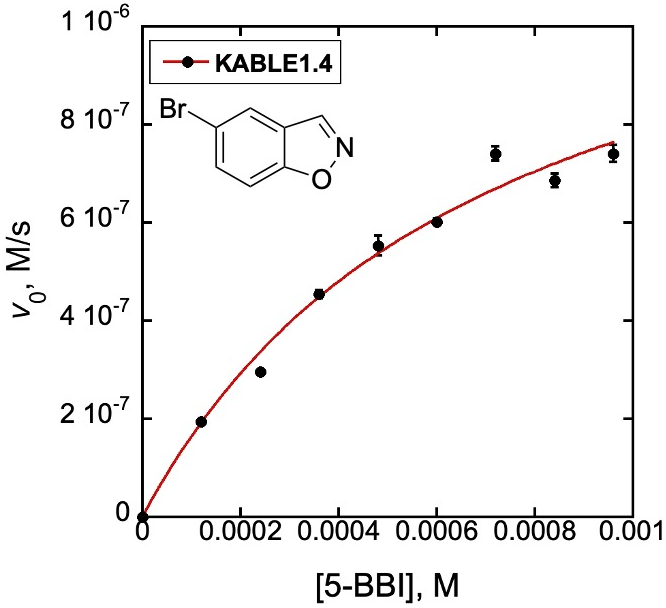 | 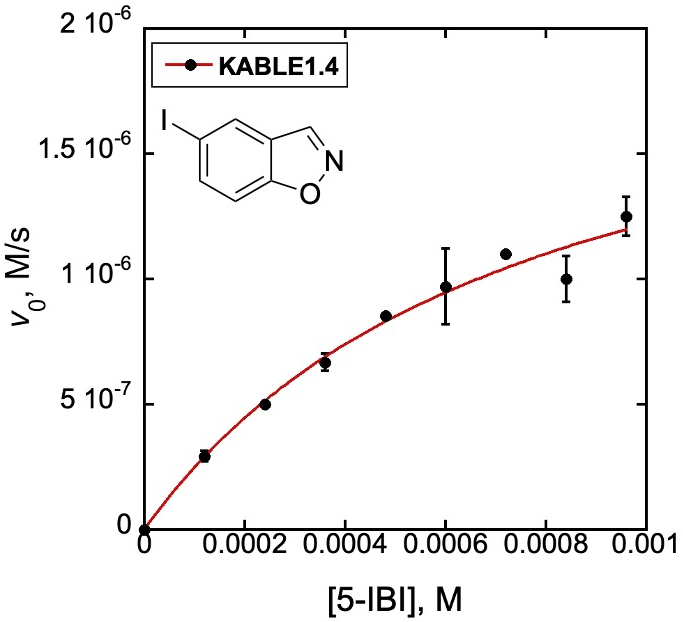 |
| 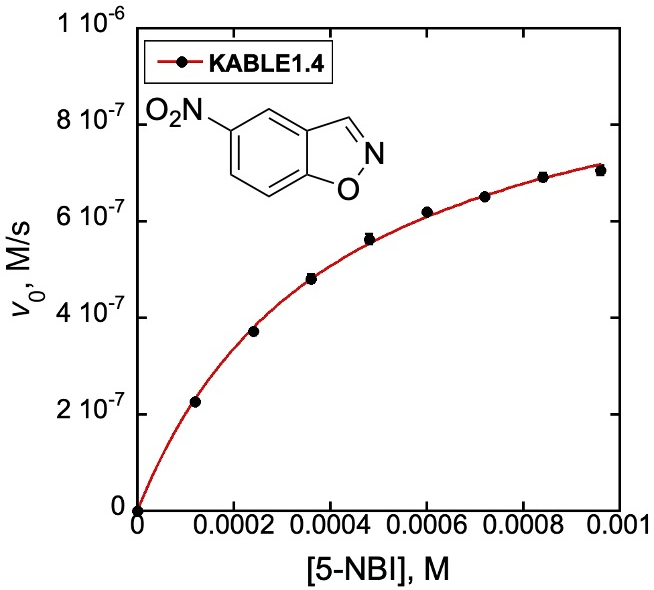 |  |  |

**Supplementary figure S3. Michaelis-Menten plots for Kemp elimination catalyzed by KABLE1.4 for different benzisoxazoles.** Final reaction mixtures contained 1 µM enzyme, 120-960 µM substrate, 1.5% acetonitrile in 20 mM Tris (pH 8.0), 100 mM NaCl at 25 °C. Kinetic parameters are summarized in Supplementary Table 2. Data are presented as the mean values, and the error bars represent standard deviations obtained from three independent measurements.

| 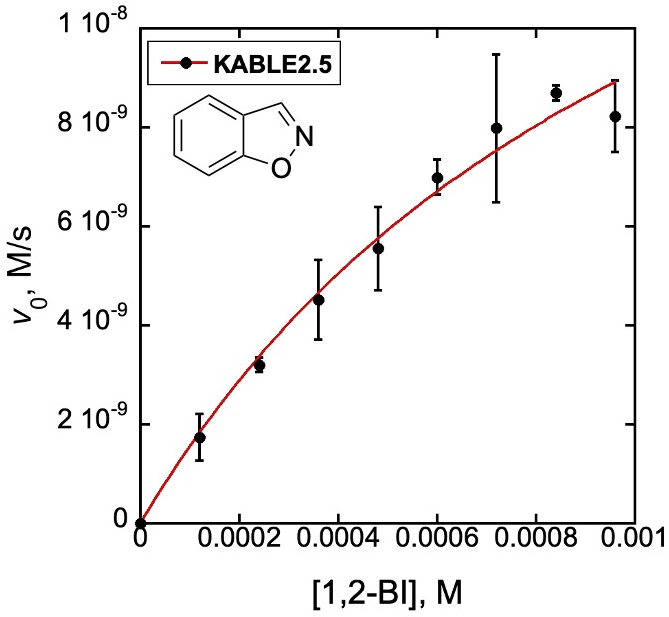 | 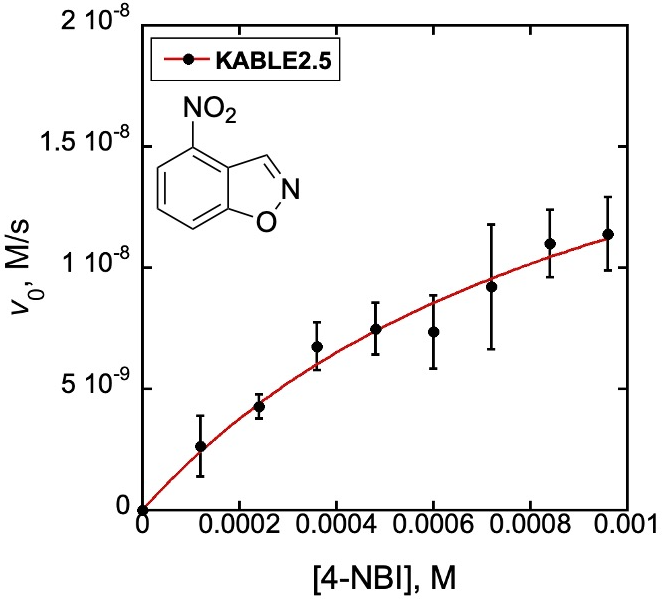 | 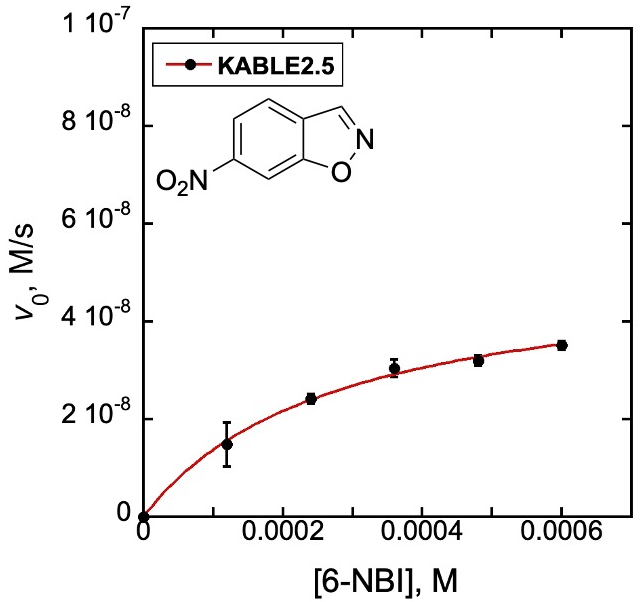 |
| --- | --- | --- |
| 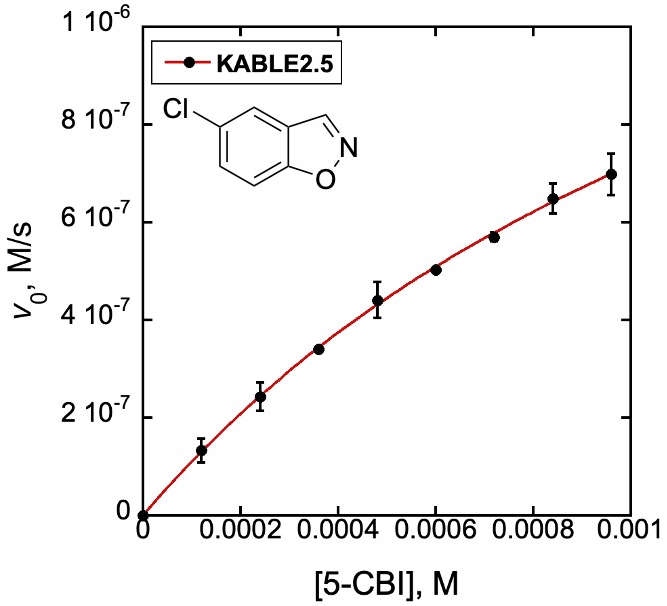 | 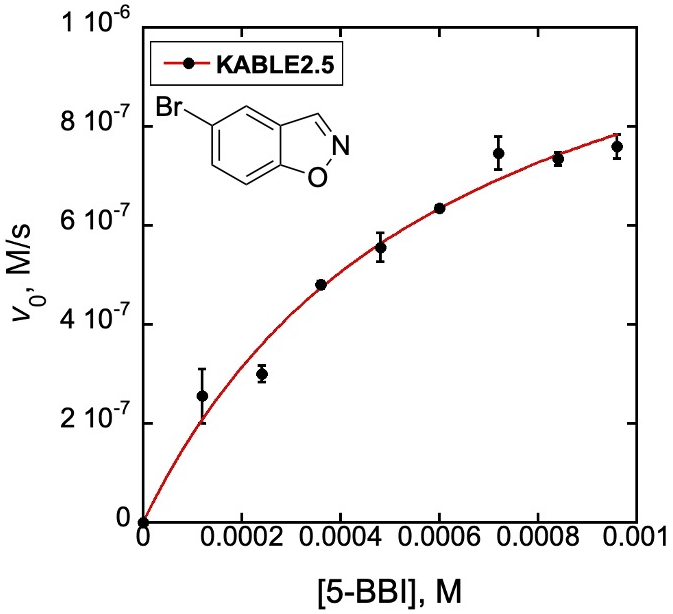 | 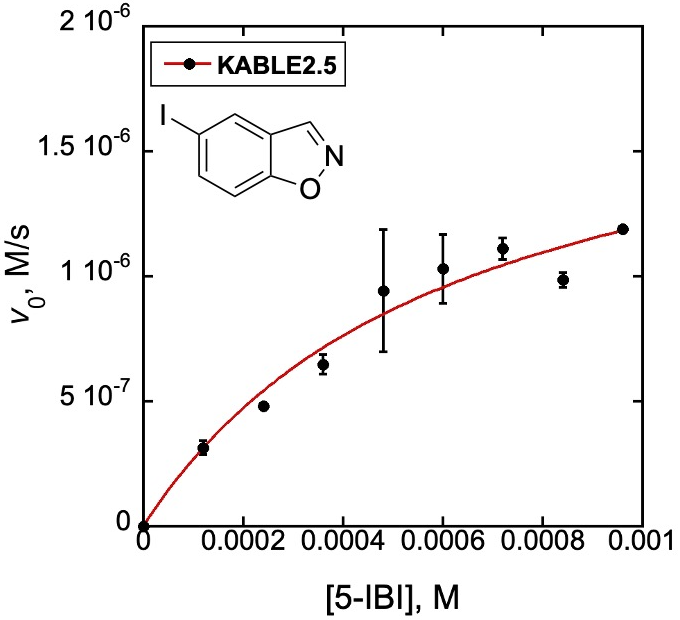 |
| 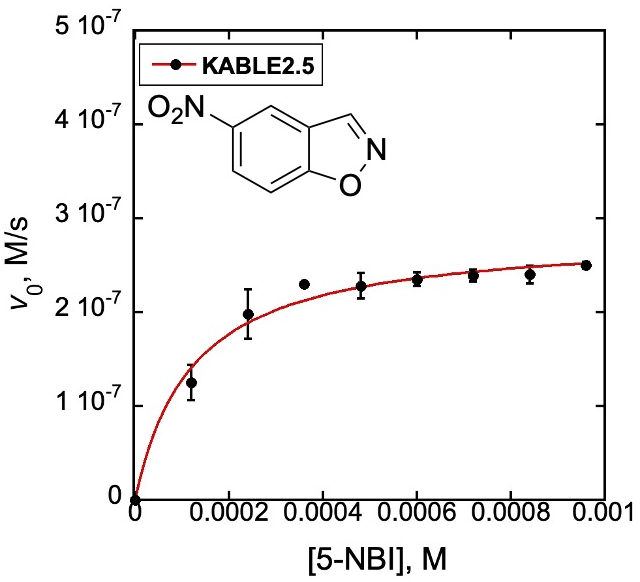 |  |  |

**Supplementary figure S4. Michaelis-Menten plots for Kemp elimination catalyzed by KABLE2.5 for different benzisoxazoles.** Final reaction mixtures contained 1 µM enzyme, 120-960 µM substrate, 1.5% acetonitrile in 20 mM Tris (pH 8.0), 100 mM NaCl at 25 °C. Kinetic parameters are summarized in Supplementary Table 3. Data are presented as the mean values, and the error bars represent standard deviations obtained from three independent measurements.

**Supplementary Tables**

**Supplementary table S1.** Catalytic efficiency (*k*_cat_/*K*_M_) and p*K*_a_ value of salicylonitrile products.

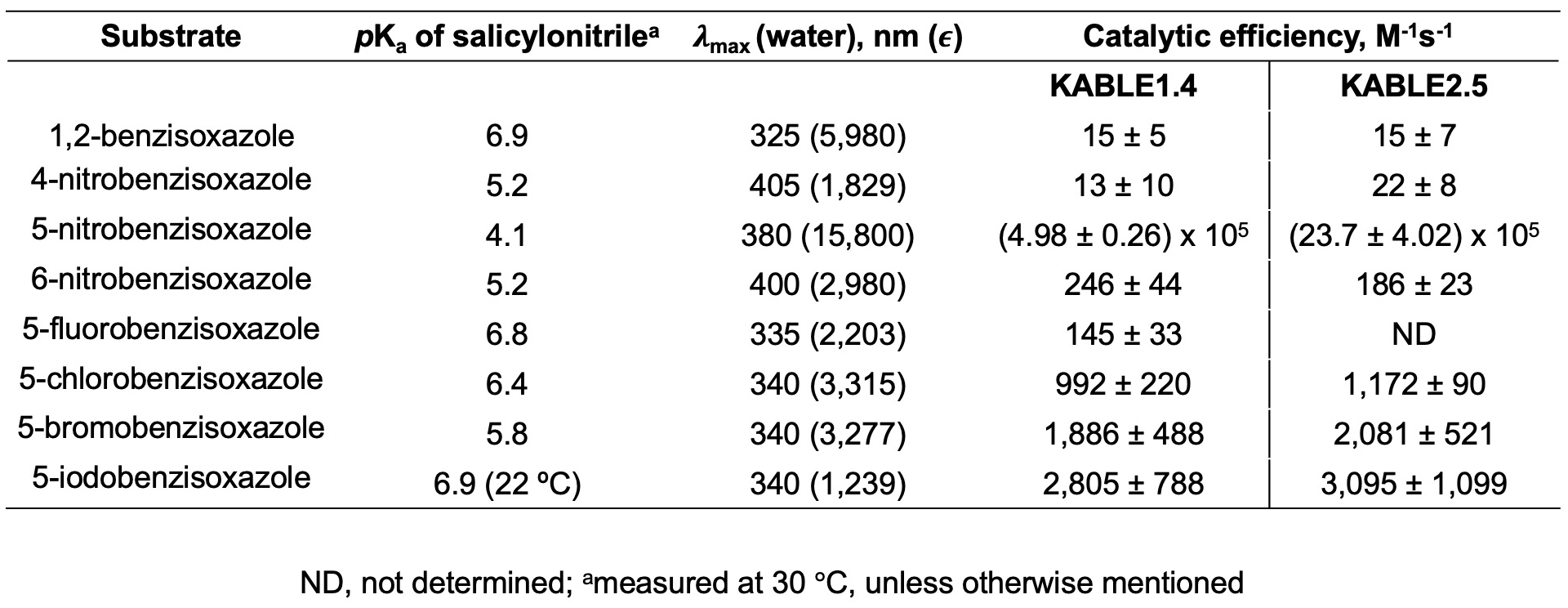

**Supplementary table S2.** Michaelis-Menten Kinetic parameters for KABLE1.4 with various benzisoxazole substrates at pH 8.0 (25 °C).

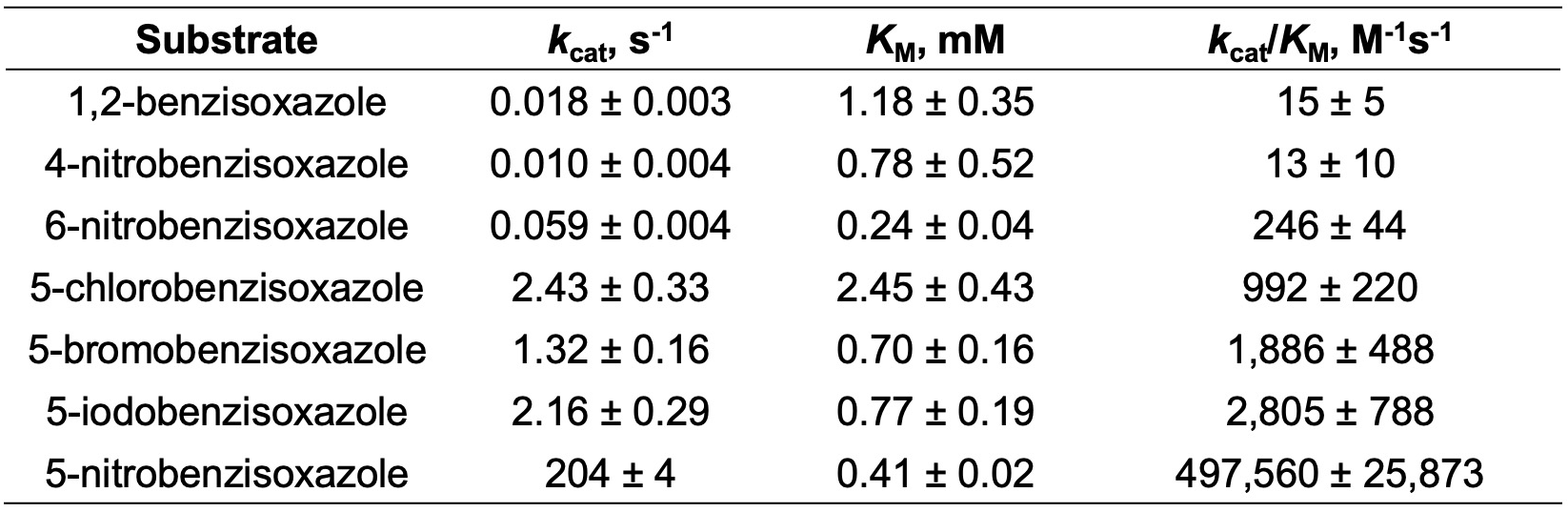

**Supplementary table S3.** Michaelis-Menten Kinetic parameters for KABLE2.5 with various benzisoxazole substrates at pH 8.0 (25 °C).

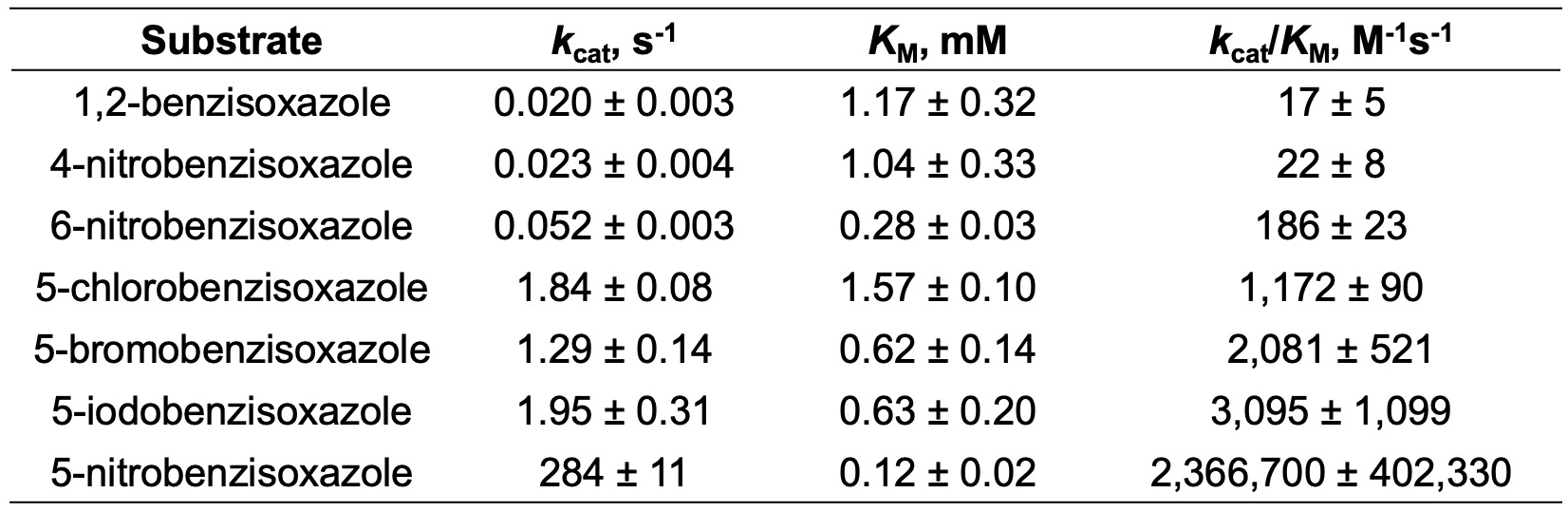
